# Mitochondrial DNA integrity and gene expression across the brooding period and among subclades of the *Heliopora* species complex

**DOI:** 10.64898/2026.12.17.774736

**Authors:** Gaurav G. Shimpi, Nina Yasuda

## Abstract

Reproduction is an energetically demanding phase for corals. Mitochondria supply this energy and can produce more reactive oxygen species as demand rises, yet how reproduction affects mitochondria has rarely been measured in the field. We used quantitative PCR to measure mitochondrial DNA (mtDNA) damage and copy number in two field comparisons of blue corals (*Heliopora*) in the Yaeyama Islands, Japan. First, in 2014, colonies of *H. coerulea* subclade coe.3 were sampled at three sites before (13 July) and during (21–28 July) the population’s brooding period (different colonies, three per group). Damage increased during brooding at Yonara Iriomote Slope (+10.7 lesions per 10 kb; *p* = 0.014) but not at Kohama Reef (KR), and the change differed between these two sites (*p* = 0.023). Copy number did not change at KR in an independent repeat run and was inconclusive elsewhere. In separate KR colonies, superoxide dismutase expression was lower during brooding (0.39-fold; *p* = 0.041), but no expression difference survived multiple-testing correction. Second, in 2017, three cryptic subclades were sampled together at one site: sp.3 had more damage than coe.3 (+5.5 lesions per 10 kb; Tukey *p* = 0.025). With small samples and unconfirmed reproductive stages, these results are exploratory. To our knowledge, these are the first measurements of mtDNA damage in wild corals across a natural reproductive period. The findings reveal variation in mtDNA damage among sites, reproductive periods and subclades, which must be accounted for when evaluating mitochondrial measures as indicators of coral health, during reproduction and beyond.

## Introduction

Sexual reproduction is one of the most energetically demanding phases of a coral’s life, and its timing and success are increasingly threatened by environmental change (Shlesinger and Loya, 2019). Gametogenesis, gamete release and brooding can raise metabolic demand, and higher respiratory activity can increase mitochondrial production of reactive oxygen species (ROS) (Lesser, 2006). Antioxidant enzyme activity in the brooding coral *Pocillopora damicornis* cycles with its lunar reproductive rhythm (Murphy et al., 2019). Reproductive cycles may also alter the proportions of somatic tissue, gametes and developing offspring within sampled coral fragments. Yet the cellular cost of reproduction, and in particular its effect on mitochondria, has rarely been measured in corals in the field. Mitochondria are central to this cost: they supply the ATP for gamete growth, they are the main source of ROS, and their genome is passed to the next generation through the egg.

Blue corals of the genus *Heliopora* are reef-building octocorals with massive aragonite skeletons. *Heliopora coerulea* (Pallas, 1766) is notably tolerant of heat stress: on Shiraho Reef, Ishigaki Island, it was the least affected dominant coral during the 1998 bleaching event (Kayanne et al., 2002). *H. coerulea* has separate sexes and an annual reproductive cycle. Females produce large eggs (over 800 µm), development begins internally, and embryos are then brooded on the colony surface for about 6–14 days before the larvae are released (Babcock, 1990). Reproduction therefore places a long and sex-specific demand on the colony: oogenesis and brooding in females, sperm production and release in males. Microsatellite analyses initially distinguished two cryptic lineages, HC-A and HC-B, in the Kuroshio region (Yasuda et al., 2014, 2015). Multiplexed inter-simple sequence repeat genotyping by sequencing (MIG-seq) later resolved two subclades within the historically defined HC-A lineage in Japan (Taninaka et al., 2021). Here we use the subclade labels in Figure 1 of Taninaka et al. (2021): coe.3 for HC-B, sp.2 for HC-A′ and sp.3 for HC-A in the present sample records. These are genetic-group labels, not formal species names. Histological observations around Sekisei Lagoon showed earlier gonadal maturation in historical HC-A than in HC-B (Taninaka et al., 2018); that study did not distinguish sp.2 from sp.3. Temporal reproductive isolation between two growth forms has also been reported in the Philippines (Villanueva, 2016). Fixed differences between historical HC-A and HC-B include single-nucleotide polymorphisms in a dopamine receptor 2-like gene and in cryptochrome-1, identifying candidates for reproductive timing rather than demonstrating their function (Iguchi et al., 2019).

**Fig. 1.**
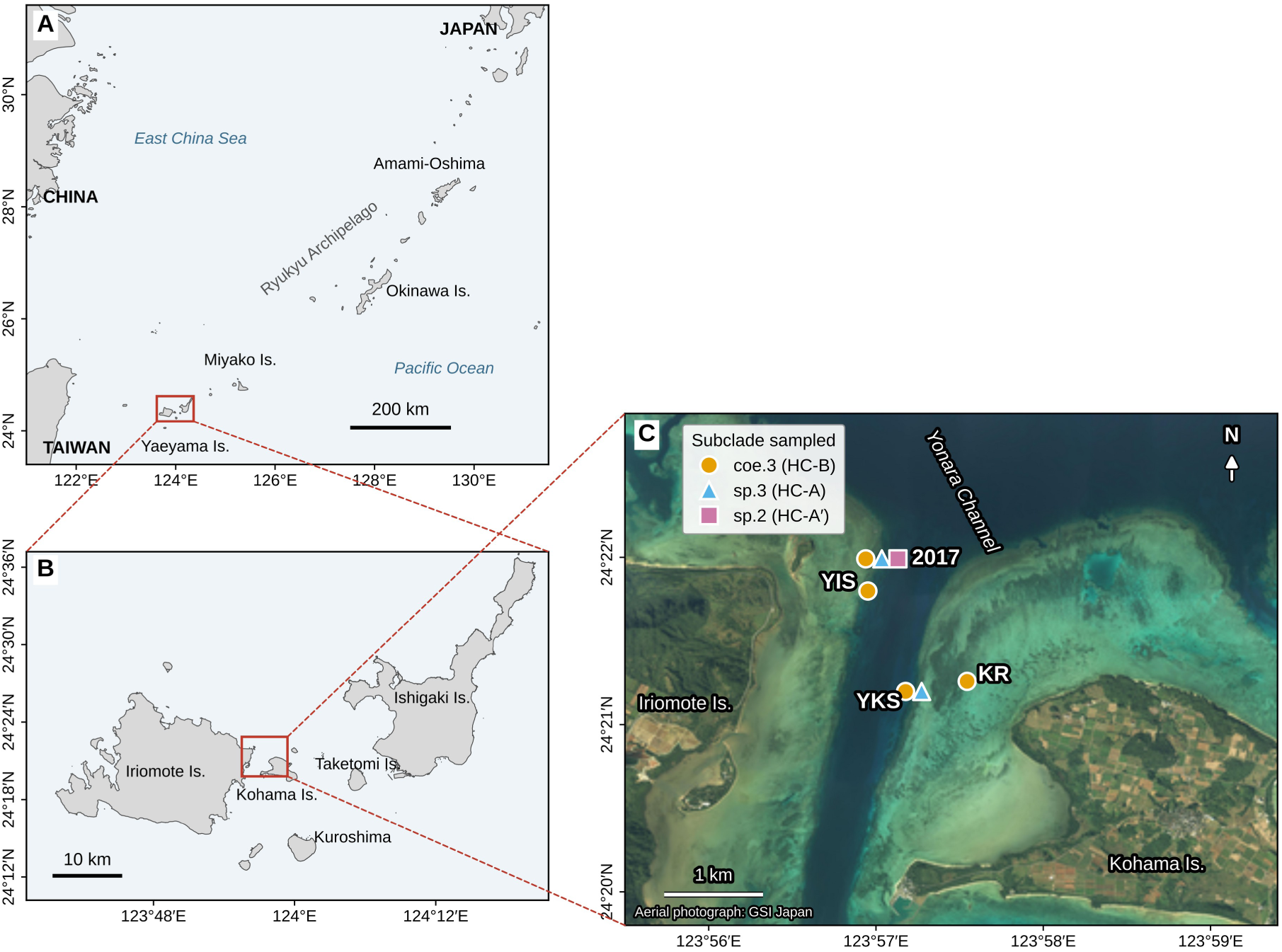
Sampling sites. (A) Ryukyu Archipelago, southern Japan; the box marks the Yaeyama Islands. (B) Yaeyama Islands; the box marks panel C. (C) Yonara Channel between Iriomote and Kohama islands, showing Kohama Reef (KR), Yonara Kohama Slope (YKS) and Yonara Iriomote Slope (YIS), sampled in July 2014, and the approximate position of the 2017 subclade panel. Marker colour and shape show the subclades sampled at each site. Aerial photograph: Geospatial Information Authority of Japan, processed by the authors. Coastlines: National Land Numerical Information (Ministry of Land, Infrastructure, Transport and Tourism, Japan) and Natural Earth. Map code was prepared with assistance from Claude (Anthropic); the authors checked the figure.

Octocoral mitochondria are unusual among animals. Their mitochondrial genomes evolve very slowly (Shearer et al., 2002; Hellberg, 2006) and encode *mtMutS*, a homologue of the bacterial mismatch-repair protein MutS (Pont-Kingdon et al., 1995; Bilewitch and Degnan, 2011). The function of mtMutS is still being worked out (Muthye et al., 2022; Shimpi and Bentlage, 2023), and octocoral mitochondrial transcripts are processed without the tRNA signals used in most animals (Shimpi et al., 2017). We previously adapted semi-long run real-time PCR (SLR-qPCR; Rothfuss et al., 2010) to the octocoral *Sclerophytum* sp. In the laboratory, heat, low pH and hydrogen peroxide each produced distinct patterns of mtDNA damage, repair and copy number (Shimpi et al., 2024). Whether such mitochondrial responses occur under natural conditions, such as reproduction, is unknown.

To our knowledge, no study has measured antioxidant and mitochondrial gene expression, mtDNA damage and mtDNA copy number across a natural reproductive period in any octocoral, or compared mtDNA integrity among cryptic *Heliopora* subclades. Here, we conducted an exploratory field study of gene expression, mtDNA integrity and mtDNA copy number in the *Heliopora* species complex. We asked whether differences between samples collected before and during the brooding period were consistent across three sites within subclade coe.3, and whether mitochondrial measurements differed among subclades coe.3, sp.2 and sp.3 collected at one site on the same date. Gene expression was examined in separate colonies from Kohama Reef to describe transcriptional variation across the brooding period. Together, these comparisons provide initial field data for examining mitochondrial DNA integrity in the context of coral reproductive ecology and cryptic diversity, and for identifying specific contrasts that warrant tests of reproductive-stage, site and subclade effects.

## Materials and Methods

### Study sites and sampling

Colonies of the *Heliopora* species complex were sampled in the Yaeyama Islands, Okinawa, Japan, around the Yonara Channel between Iriomote and Kohama islands (Figure 1). The 2014 reproductive comparison focused on coe.3 (HC-B) at three sites: Kohama Reef (KR; inside the reef lagoon of Kohama Island; 24°21′15″ N, 123°57′33″ E), and the Kohama (YKS; 24°21′12″ N, 123°57′13″ E) and Iriomote (YIS; 24°21′48″ N, 123°56′57″ E) reef slopes of the Yonara Channel between Kohama and Iriomote islands. YIS was characterised as exposed to strong tidal currents; regional hydrodynamics are described by Tamura et al. (2005), but flow was not measured in this study. The sites lie within 2 km of one another but differ in habitat: KR is inside the reef, whereas YKS, YIS and the 2017 site lie at reef edges along the channel (Figure 1C). This allowed coe.3 to be compared between habitats on the same dates, and the three subclades to be compared where they co-occur. Colonies were sampled at all three sites before brooding (13 July) and again during the brooding period (Table 1). Different colonies were sampled at KR and YIS on 21 July and at YKS on 28 July (all three YKS colonies female). Separate KR colonies were sampled for gene expression before (13 July) and during brooding (25 July). Both expression groups contained one female and two males. Here, “during brooding” denotes the population’s reproductive period and does not imply that male colonies brood larvae. On 13 July, colonies were collected at 0.6–2.6 m depth and 28–32 °C (KR 1.2–1.5 m and 28–30 °C; YKS 0.8–1.5 m and 30 °C; YIS 0.6–2.6 m and 29–32 °C). Subclade assignments were based on field records and confirmed by MIG-seq genotyping following Taninaka et al. (2021) (H. Taninaka, unpublished data). Sex was recorded from gonad dissection, following Taninaka et al. (2018), where available. Sex was not recorded for the 21 July colonies. Fragments were taken for MIG-seq analysis, gonad examination and RNA (preserved in RNAlater). Expression and mtDNA analyses used different colonies and, during brooding at KR, different dates (25 and 21 July, respectively), so their correspondence is descriptive rather than an individual-level association.

**Table 1.** Sampling design. The 2014 reproductive comparison used coe.3 (HC-B). The 2017 panel compared coe.3, sp.2 and sp.3. Each row contains three different colonies. F, female; M, male; mtDNA, mitochondrial DNA. The historical labels HC-A, HC-A′ and HC-B correspond to sp.3, sp.2 and coe.3, respectively, in the sample records.

| **Dataset** | **Site** | **Phase / subclade** | **Date** | **Colonies** |
|---|---|---|---|---|
| Gene expression | KR | Before brooding | 13 Jul 2014 | SHC417 (M), SHC418 (F), SHC419 (M) |
| Gene expression | KR | During brooding | 25 Jul 2014 | SHC621 (F), SHC622 (M), SHC623 (M) |
| mtDNA | KR | Before brooding | 13 Jul 2014 | SHC413 (F), SHC414 (F), SHC415 (M) |
| mtDNA | KR | During brooding | 21 Jul 2014 | SHC608, SHC612, SHC614 |
| mtDNA | YIS | Before brooding | 13 Jul 2014 | SHC422 (M?), SHC423 (F?), SHC424 |
| mtDNA | YIS | During brooding | 21 Jul 2014 | SHC593, SHC595, SHC596 |
| mtDNA | YKS | Before brooding | 13 Jul 2014 | SHC426, SHC427, SHC428<sup>a</sup> |
| mtDNA | YKS | During brooding | 28 Jul 2014 | SHC699 (F), SHC701 (F)<sup>b</sup>, SHC706 (F) |
| mtDNA subclade panel | Yonara Channel (west) | sp.3 | 13 Jun 2017 | SHC1170, SHC1171, SHC1172 |
| mtDNA subclade panel | Yonara Channel (west) | sp.2 | 13 Jun 2017 | SHC1180, SHC1181, SHC1182 |
| mtDNA subclade panel | Yonara Channel (west) | coe.3 | 13 Jun 2017 | SHC1160, SHC1161, SHC1162 |

<sup>a</sup> Recorded in the field as B-like; assigned to coe.3 by MIG-seq (H. Taninaka, unpublished data). <sup>b</sup> Excluded from copy number (*SRP54* failed; *n* = 2); retained for damage (*n* = 3). Question marks denote uncertain sex assignments; where sex is not given, it was not recorded. “During brooding” refers to the population’s reproductive period. KR, Kohama Reef; YIS, Yonara Iriomote Slope; YKS, Yonara Kohama Slope; *SRP54*, signal recognition particle 54.

For the subclade comparison, three colonies each of coe.3, sp.2 and sp.3 were collected on the western side of the Yonara Channel (approximately 24°21′59″ N, 123°57′02″ E; Figure 1C) on 13 June 2017 and preserved in ethanol. Reproductive stages were not confirmed for this panel. The revised subclade labels are applied retrospectively and were not available when the 2014 sampling began.

### Gene expression

Total RNA was extracted using TRIzol (Invitrogen, USA) following the manufacturer’s instructions. Contaminating DNA was eliminated from RNA extracts with the help of RQ RNase-free DNase (Promega, USA) according to the manufacturer’s protocol. RNA was further purified using sodium acetate-ethanol precipitation. The quantity and purity of RNA were estimated using a Qubit 3.0 Fluorometer (Invitrogen, USA) and Nanodrop ND-1000 spectrophotometer (Thermo Fisher Scientific, USA). RNA samples with absorbance at OD260/280 and OD260/230 ratio ∼2.0 were used for further analysis. For each sample, ∼1 µg of total RNA was reverse transcribed using the ProtoScript II First Strand cDNA Synthesis Kit (NEB, Germany) with an anchored oligo-(dT) primer in 20 µl reactions according to the protocol provided with the kit. Twelve genes were amplified by SYBR Green quantitative polymerase chain reaction (qPCR) on a StepOnePlus system (Applied Biosystems): nine targets—dopamine receptor 2-like (D2R; annotated by sequence similarity, ligand unknown), mitochondrial MutS homologue (*mtMutS*), cryptochrome 1 (*CRY1*), cytochrome c oxidase subunit I (*COI*), superoxide dismutase (*SOD*), catalase (*CAT*), glutathione peroxidase (*GPX*), and heat-shock proteins 70 and 90 (*HSP70* and *HSP90*)—and three candidate reference genes: beta-actin (*ACTB*), ribosomal protein L12 (*RPL12*) and signal recognition particle 54 (*SRP54*). Each 15 µl reaction contained 1× KAPA SYBR FAST qPCR Master Mix (Kapa Biosystems) with ROX High reference dye, 500 nM of each primer and 1 µl of cDNA diluted 1:1 with nuclease-free water. Cycling was 95 °C for 3 min, then 40 cycles of 95 °C for 5 s and 60 °C for 25 s, followed by a melting curve. Primer sequences are given in Supplementary Table S1. Each cDNA was run in technical duplicate. All samples for a given gene were run on the same plate (sample maximisation; Hellemans et al., 2007). *ACTB* was run on both plates from the same cDNA. No-template controls were included.

Quantification cycles (Cq) and amplification efficiencies were obtained with LinRegPCR 2017.1, using the mean efficiency of each amplicon (Ruijter et al., 2009). Candidate reference genes were selected from those evaluated in *Sinularia cf. cruciata* (now *Sclerophytum* sp.) under temperature and pH stress (Shimpi et al., 2016) and assessed for stability in the present samples. *ACTB* and *RPL12* were used for normalisation. *SRP54* was rejected because of low efficiency (1.76), late amplification (Cq about 31), poor duplicate agreement and drift relative to the other two references. One *ACTB* well that differed by 1.1 cycles from its duplicate, and from the same sample on the second plate, was excluded. Technical duplicates were averaged on the log scale, so the colony was the experimental unit (*n* = 3 per group).

### mtDNA copy number and damage

Total DNA was extracted with the NucleoSpin Tissue kit (Macherey-Nagel, Germany) following the manufacturer’s instructions, as in Shimpi et al. (2024), from fragments preserved in ethanol, and quantified with a Qubit 3.0 Fluorometer (Invitrogen, USA). DNA was diluted to 5 ng µl⁻¹ (100 ng in 20 µl) and amplified with three assays: a short *COI* fragment (96 bp), a long *COI* fragment (1,124 bp) and an intron-containing fragment of the single-copy nuclear gene *SRP54* (184 bp). Each 15 µl reaction contained 1× KAPA SYBR FAST qPCR Master Mix (Kapa Biosystems) with ROX High reference dye, 500 nM of each primer and 5 ng of DNA. Cycling was 95 °C for 3 min, then 40 cycles of 95 °C for 5 s and 60°C for 25 s (*SRP54*), 20 s (short *COI*) or 40 s (long *COI*), followed by a melting curve. Each assay was run on a single plate with all samples in technical duplicate. Efficiency for the long *COI* fragment came from LinRegPCR (1.764). For *SRP54* (1.804) and short *COI* (1.825), efficiencies and Cq values were estimated from raw amplification curves with a Python implementation of the LinRegPCR approach. On two plates analysed with both methods, it reproduced LinRegPCR’s mean efficiency to within 0.012, and Cq to a standard deviation (SD) of 0.02–0.03 cycles.

In an independent replicate run (14 March 2018), the six KR mtDNA colonies were amplified in triplicate with short *COI*, long *COI* and two nuclear references, *SRP54* and *ACTB*, together with no-template controls. This run used 20 µl reactions and 40 cycles of 95 °C for 15 s and 60 °C for 30 s. Copy number was calculated against each nuclear reference separately. Short *COI* amplification curves were missing for one colony sampled during brooding (SHC614), so damage in this run compares three colonies before brooding with two during brooding.

Starting quantities were calculated as N₀ = threshold ÷ E^Cq^, where E is amplification efficiency and Cq is the quantification cycle. Relative mtDNA copy number was the ratio of short *COI* to *SRP54*. mtDNA damage followed the semi-long run quantitative real-time PCR (SLR-qPCR) approach (Rothfuss et al., 2010; Shimpi et al., 2024). The amplification of the long fragment relative to the short fragment in each colony, r, was expressed relative to the mean of the reference group. The reference group was the before-brooding colonies of the same site, or coe.3 for the 2017 panel. Lesions per 10 kb were calculated in two ways:

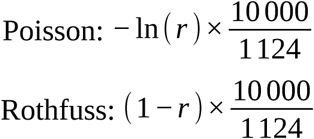

The Poisson form assumes lesions are randomly distributed and that one lesion blocks amplification (Santos et al., 2006; Furda et al., 2014). The Rothfuss form is its linear approximation at low damage. Negative values indicate fewer lesions than in the reference group. *SRP54* failed or amplified late in five colonies (SHC701, AMM6, KAT9, KAT10, KAT12; KAT10 and KAT12 also showed an off-target melt peak). These were excluded from copy-number analysis but kept for damage, which does not use *SRP54*. A first run of the short *COI* assay with poor duplicate agreement (1–2.5 cycles) was replaced by a repeat run. Wells labelled SHC520 on two plates were treated as SHC524, the colony listed at that position in the plate map and sample records.

### Statistics

All analyses used colony means of log-transformed quantities. For gene expression, the null hypothesis was equal mean normalised expression before and during brooding, tested with two-sided Student’s *t*-tests (degrees of freedom, df = 4). The *p*-values were corrected across the nine targets by the Benjamini–Hochberg method (Benjamini and Hochberg, 1995). For mtDNA, within-site changes were tested with Welch’s *t*-test (null: equal means before and during brooding). Interaction contrasts tested whether the change differed between KR and YIS, which were sampled on the same dates. Subclades were compared by one-way analysis of variance (ANOVA) with Tukey’s honestly significant difference (HSD) test (null: equal means among sp.3, sp.2 and coe.3). Subclade coe.3 colonies of the 2017 panel were also compared with the 2014 coe.3 colonies sampled before brooding (Welch’s t-test; null hypothesis: equal means). All colonies were amplified on the same plate for each assay, so values from the two years are directly comparable. Results were checked with efficiency fixed at 2.0, leave-one-colony-out analysis, each long-fragment duplicate analysed alone and, for copy number, an *SRP54*-independent normalisation (short *COI* per unit DNA input) and the replicate run. Gene-expression *p*-values were adjusted across nine targets, and Tukey’s HSD adjusted pairwise subclade comparisons. Associations between mtDNA measures were tested with Pearson correlations on colony values centred within each sampling group (null hypothesis: no correlation; degrees of freedom reduced by the number of groups) and with a permutation test that shuffled values within groups (20,000 permutations). The wider set of mtDNA analyses was not jointly adjusted for multiple testing and is exploratory. Figures show individual colonies with group means, and effect sizes with 95% confidence intervals (CIs). Analyses used Python 3.13 with SciPy 1.18 and statsmodels 0.15. All raw instrument files, sample metadata and the analysis code that reproduces every result are provided as Supplementary Data S1.

Claude (Anthropic) was used to assist with drafting the analysis code. The authors checked the code and results and take full responsibility for the analyses.

## Results

### *SOD* expression was lower during brooding, but no target remained significant after correction

The two reference genes were stable between groups (geNorm stability measure *M* = 0.33 for both). Relative to each other they changed by only 0.11 log₂ units, and neither differed between groups on its own (*ACTB p* = 0.92, *RPL12 p* = 0.74).

*SOD* expression was 2.6-fold lower during brooding than before (fold change 0.39, 95% CI 0.16–0.94; *p* = 0.041; Table 2, Figure 2). This did not survive correction for nine targets (*q* = 0.37). The decrease held with each alternative reference set (*p* = 0.028–0.063) and when any one colony was left out (log₂ fold change −1.00 to −1.66). It was seen in all three colonies sampled during brooding: the female and both males (−1.39, −0.90 and −1.76 log₂ units relative to the before-brooding mean). *D2R* expression was about half as high during brooding (0.52, 95% CI 0.15–1.82; *p* = 0.22), but most of the decrease came from one male colony (SHC623; −2.07 log₂ units), while the female was close to the before-brooding level (−0.14). *mtMutS* was 1.46-fold higher (95% CI 0.68–3.12; *p* = 0.24), with similar increases in all three brooding colonies (+0.49 to +0.58 log₂ units). No difference in mitochondrial *COI* transcripts was detected (0.89-fold). *HSP70* (0.96, 95% CI 0.62–1.50), *GPX* (0.90, 0.62–1.31) and *HSP90* (0.87, 0.50–1.52) showed no detectable differences. Their confidence intervals exclude changes larger than about 1.6-fold (*HSP70*, *GPX*) and 2-fold (*HSP90*). No differences were detected for *CAT*, *CRY1* or *COI* (Table 2).

**Fig. 2.**
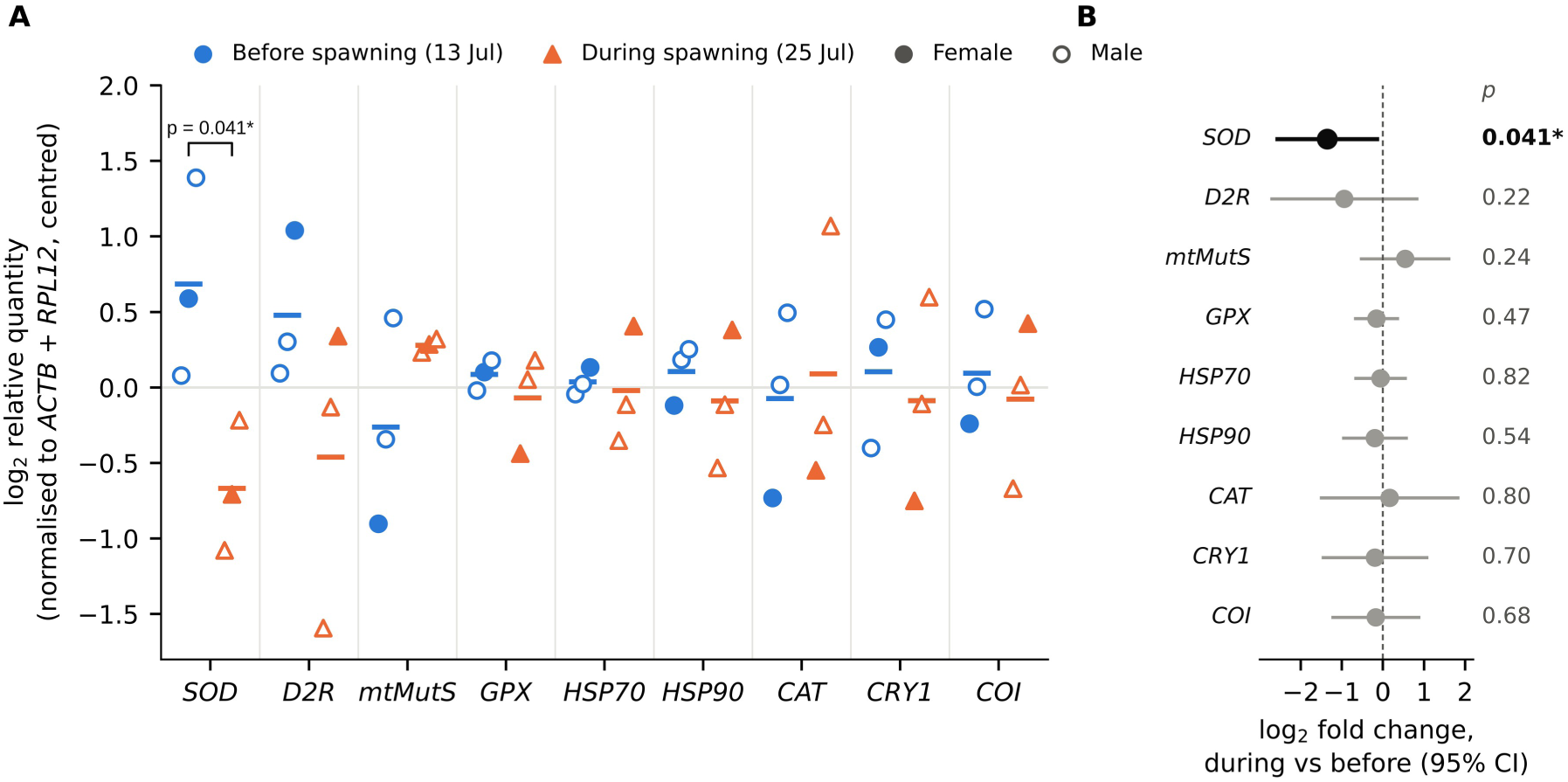
Gene expression in *Heliopora coerulea* subclade coe.3 at Kohama Reef before (13 July 2014) and during brooding (25 July 2014); each group contains three colonies (one female and two males). (A) Normalised expression of each colony (circles, before; triangles, during; filled, female; open, male); bars show group means. (B) Fold change during vs before brooding with 95% confidence intervals. Expression was normalised to beta-actin (*ACTB*) and ribosomal protein L12 (*RPL12*); *SOD*, superoxide dismutase; *D2R*, dopamine receptor 2-like; *mtMutS*, mitochondrial MutS homologue; *GPX*, glutathione peroxidase; *HSP70* and *HSP90*, heat-shock proteins 70 and 90; *COI*, cytochrome c oxidase subunit I; *CRY1*, cryptochrome 1; *CAT*, catalase. p, Student’s t-test (unadjusted); q, Benjamini–Hochberg-adjusted *p*-value across the nine targets (also given in Table 2); none is below 0.05. * and black, unadjusted *p* < 0.05; grey, *p* ≥ 0.05. Plotting code was prepared with assistance from Claude (Anthropic); the authors checked the figures.

**Table 2.** Gene expression during brooding relative to before brooding at Kohama Reef (*n* = 3 colonies each; normalised to *ACTB* and *RPL12*). Fold change is the ratio of expression during to before brooding. *p*, unadjusted two-sided Student’s *t*-test *p*-value (4 degrees of freedom); *q*, Benjamini–Hochberg-adjusted *p*-value across nine targets; CI, confidence interval; *ACTB*, beta-actin; *RPL12*, ribosomal protein L12. *mtMutS*, mitochondrial MutS homologue. Other target-gene abbreviations and functions are listed in the table.

| **Gene** | **Function** | **Fold change** | **95% CI** | ***p*** | ***q*** |
|---|---|---|---|---|---|
| *SOD* | Superoxide dismutase | 0.39 | 0.16–0.94 | 0.041 | 0.37 |
| *D2R* | Dopamine receptor 2-like | 0.52 | 0.15–1.82 | 0.22 | 0.73 |
| *mtMutS* | Putative mitochondrial DNA repair | 1.46 | 0.68–3.12 | 0.24 | 0.73 |
| *GPX* | Glutathione peroxidase | 0.90 | 0.62–1.31 | 0.47 | 0.82 |
| *HSP90* | Heat-shock protein 90 | 0.87 | 0.50–1.52 | 0.54 | 0.82 |
| *COI* | Cytochrome c oxidase subunit I | 0.89 | 0.42–1.88 | 0.68 | 0.82 |
| *CRY1* | Cryptochrome 1 | 0.88 | 0.36–2.15 | 0.70 | 0.82 |
| *CAT* | Catalase | 1.12 | 0.35–3.64 | 0.80 | 0.82 |
| *HSP70* | Heat-shock protein 70 | 0.96 | 0.62–1.50 | 0.82 | 0.82 |

### mtDNA damage increased at YIS and was higher in sp.3 than coe.3

At KR, where expression was measured, mtDNA damage showed no detectable difference between before and during brooding (−2.6 lesions per 10 kb, *p* = 0.59; Table 3, Figure 3D). The independent replicate run of the same colonies gave the same result (+0.5 lesions per 10 kb, *p* = 0.91; three vs two colonies).

**Fig. 3.**
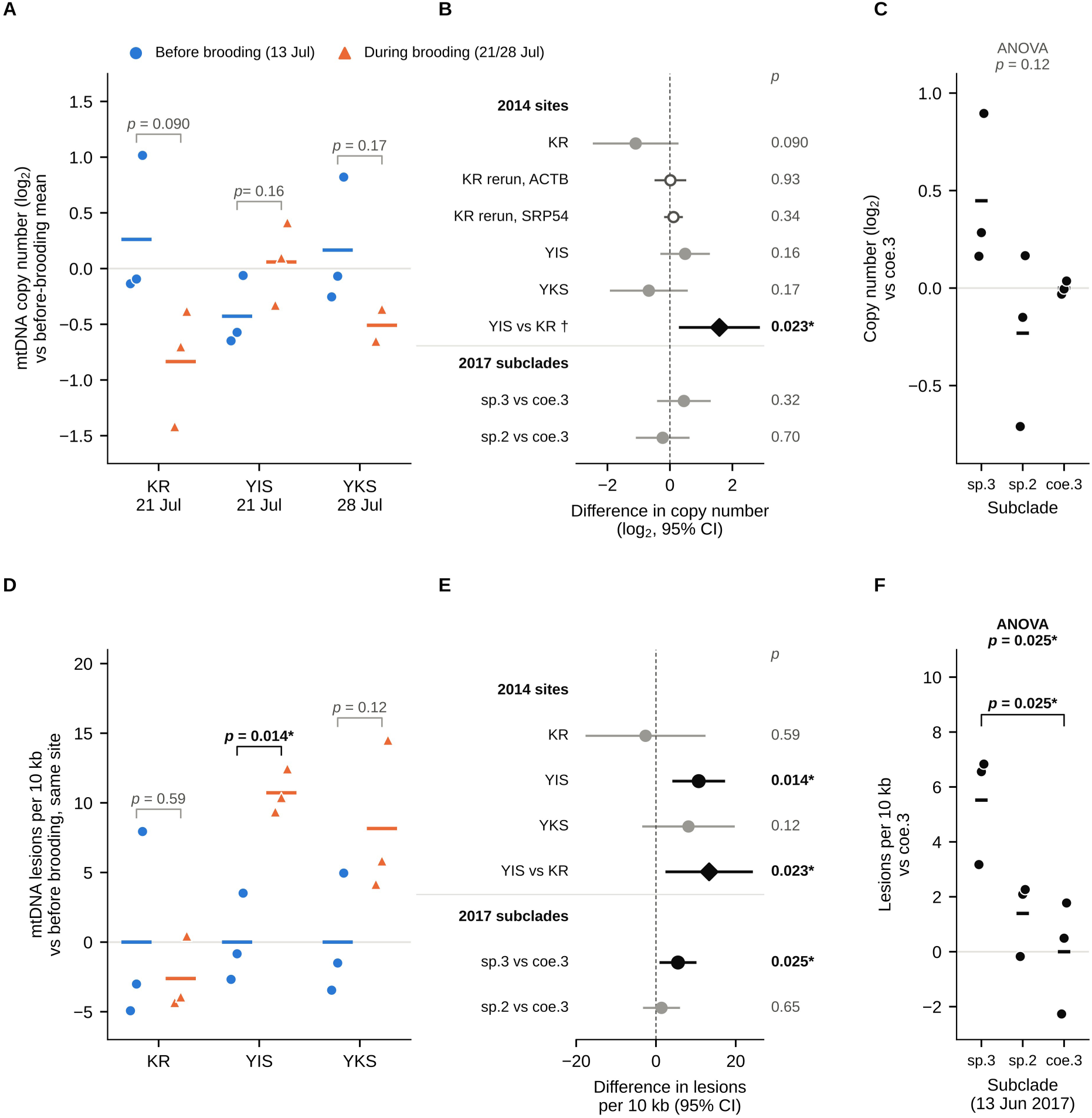
Mitochondrial DNA (mtDNA) copy number and damage in the *Heliopora* species complex. **(A)** Copy number (normalised to *SRP54*) before (13 July 2014) and during brooding (21 or 28 July 2014) at three sites, relative to the overall before-brooding mean. (B) Change in copy number with 95% confidence intervals: within-site changes (Welch’s t-test), the KR repeat run normalised to *ACTB* or *SRP54* (open circles), the difference in change between YIS and KR (diamond), and subclades sp.3 and sp.2 relative to coe.3 (Tukey HSD). (C) Copy number among subclades sp.3, sp.2 and coe.3 (Yonara, 13 June 2017), relative to coe.3. (D) mtDNA lesions per 10 kb (Poisson) relative to before-brooding colonies of the same site. (E) Change in lesions per 10 kb, as in (B). (F) Lesions per 10 kb among subclades, relative to coe.3. Points are colonies; bars are means. * and black, p < 0.05; grey, p ≥ 0.05. † Not supported by the *SRP54*-independent normalisation (*p* = 0.47). YKS copy number, n = 3 vs 2 (SHC701 excluded). KR, Kohama Reef; YIS, Yonara Iriomote Slope; YKS, Yonara Kohama Slope; *SRP54*, signal recognition particle 54; *ACTB*, beta-actin; HSD, honestly significant difference. Each group contains three colonies unless otherwise indicated. The repeat run used the same KR colonies; it does not add biological replication. Plotting code was prepared with assistance from Claude (Anthropic); the authors checked the figures.

**Table 3.** Mitochondrial DNA (mtDNA) damage and copy number. Damage = Poisson lesions per 10 kb relative to the reference group; copy number = fold change relative to the reference group, except for the YIS-minus-KR interaction, which is a difference between changes on the log₂ scale. Within-site tests are Welch’s *t*-tests; subclade tests are Tukey’s honestly significant difference (HSD) tests. Unless marked, values come from the main plates (23 and 26 March 2018); the KR replicate row is the independent run of 14 March 2018, with *ACTB*-normalised values in brackets. KR, Kohama Reef; YIS, Yonara Iriomote Slope; YKS, Yonara Kohama Slope; *SRP54*, signal recognition particle 54; *ACTB*, beta-actin. Each sampling group contains three colonies, except the YKS during-brooding group for *SRP54*-normalised copy number (*n* = 2). The KR replicate is a repeat assay of the same colonies; its damage estimate compares three with two colonies (curve data missing for SHC614). —, not measured in that run.

| **Comparison** | **Damage (per 10 kb)** | ***p*** | **Copy number (*SRP54*)** | ***p*** | **Copy number (per DNA input)** | ***p*** |
|---|---|---|---|---|---|---|
| KR: brooding vs before | −2.6 | 0.59 | 0.47 | 0.09 | 0.91 | 0.58 |
| KR replicate run: brooding vs before | +0.5 | 0.91 | 1.08 (1.01) | 0.34 (0.93) | — | — |
| YIS: brooding vs before | +10.7 | 0.014 | 1.40 | 0.16 | 1.05 | 0.71 |
| YKS: brooding vs before | +8.2 | 0.12 | 0.63 | 0.17 | 0.97 | 0.77 |
| YIS minus KR, difference in change | +13.3 | 0.023 | 1.58 log<sub>2</sub> (not robust) | 0.023 | 0.20 log<sub>2</sub> | 0.47 |
| sp.3 vs coe.3 | +5.5 | 0.025 | 1.36 | 0.32 | 0.71 | 0.14 |
| sp.2 vs coe.3 | +1.4 | 0.65 | 0.85 | 0.70 | 0.58 | 0.023 |
| sp.3 vs sp.2 | +4.1 | 0.076 | 1.60 | 0.11 | 1.24 | 0.38 |

At YIS, the long-to-short *COI* amplification ratio was lower during brooding than before it. This corresponds to 10.7 more lesions per 10 kb (95% CI 4.1–17.3; Welch *p* = 0.014; Figure 3D). With the Rothfuss formula the increase was 6.6 lesions per 10 kb (Welch *p* = 0.062). The change at YIS differed from that at KR, which was sampled on the same date (difference 13.3 lesions per 10 kb, 95% CI 2.4–24.3; *p* = 0.023; Figure 3E). At YKS, where all three brooding colonies were female, the increase was similar in direction but not significant (+8.2, *p* = 0.12).

Long-fragment duplicates were noisy (median difference 0.83 cycles). Even so, the YIS increase held whichever duplicate was used (+7.5 to +14.0 lesions per 10 kb). In the 2017 subclade panel, damage differed among subclades (one-way ANOVA *p* = 0.025; Figure 3F). Subclade sp.3 carried 5.5 more lesions per 10 kb than coe.3 (Tukey *p* = 0.025) and 4.1 more than sp.2 (Tukey *p* = 0.076). No difference was detected between sp.2 and coe.3 (*p* = 0.65). Subclade coe.3 colonies sampled in 2017 had estimated mtDNA damage similar to that of the 2014 coe.3 colonies sampled before brooding (+0.1 lesions per 10 kb, 95% CI −4.7 to 4.9; p = 0.97; Supplementary Data S1).

In 2014, three sp.3 colonies sampled at YKS on 17 July, after gamete release, showed about 16 lesions per 10 kb relative to the 2014 coe.3 colonies sampled before brooding, but subclade and reproductive state are confounded in this comparison. Archived DNA from 2007–2011 showed 8–25 apparent lesions per 10 kb as site means (individual colonies 6–40). Storage-related degradation could contribute to these values and cannot be separated from biological differences (Supplementary Table S2).

### No consistent evidence of mtDNA copy-number change at Kohama Reef

In the replicate analysis, no significant difference in mtDNA copy number was detected at Kohama Reef (KR) between sampling periods, regardless of whether the measurements were normalised to *ACTB* (1.01-fold, p = 0.93) or *SRP54* (1.08-fold, p = 0.34). The two reference genes showed similar technical variation in the replicate analysis (triplicate SD = 0.17 cycles for both).

However, the main SRP54 plate suggested a decrease in mtDNA copy number at KR (0.47-fold, *p* = 0.09) and an increase at YIS (1.40-fold, *p* = 0.16), with a significant difference between the changes observed at the two locations (*p* = 0.023; Figure 3A, B). The KR decrease was not reproduced in the replicate run, which included only KR colonies. Notably, the six KR DNA samples showed greater variation on the main *SRP54* plate (2.0 log₂ units) than in the replicate run (0.9 log₂ units), suggesting reduced consistency in the main-plate measurements.

To further assess whether the observed patterns depended on the choice of reference gene, we examined mtDNA quantity using short-*COI* measurements relative to DNA input, without *SRP54* normalisation. This analysis showed no significant change at KR (0.91-fold, *p* = 0.58) and no significant difference between the changes at KR and YIS (*p* = 0.47). The main *SRP54* plate also showed greater variability among colonies and between duplicate wells than the mitochondrial assay. In addition, *SRP54* Cq values showed substantial sensitivity to threshold placement, shifting by 3.3–5.7 cycles across wells, rather than by a consistent amount. Within sampling groups, *SRP54* quantity per DNA input was also lower in colonies with higher estimated mtDNA damage (r = −0.66, p = 0.003; permutation p = 0.04; 26 colonies in nine groups), whereas short-COI quantity per DNA input was not associated with damage (r = 0.05, p = 0.85; Supplementary Figure S1). *SRP54*-normalised copy number was therefore not independent of the damage estimates. Together, these observations indicate that the apparent location-specific differences in the main *SRP54* plate were not robust across analytical approaches.

We also found no significant differences in *SRP54*-normalised mtDNA copy number among subclades (ANOVA, *p* = 0.12; Figure 3C). In contrast, the *SRP54*-independent analysis indicated higher mtDNA quantity in coe.3 (*p* = 0.027). As the two analytical approaches produced different patterns, the evidence was insufficient to establish consistent differences in mtDNA copy number among subclades. Compared with the 2014 coe.3 colonies sampled before brooding, 2017 coe.3 colonies had similar SRP54-normalised copy number (1.13-fold; p = 0.37) and slightly higher short-COI quantity per DNA input (1.27-fold; p = 0.03). Across the seven coe.3 groups (2014 site × period, and 2017), group means of short-COI quantity per DNA input differed by at most 1.4-fold, compared with 2.1-fold for SRP54-normalised copy number.

Overall, we found no reproducible evidence of temporal change in mtDNA copy number at KR. Differences between locations and among subclades were dependent on the analytical approach and therefore remain unresolved.

## Discussion

This study adds a mitochondrial perspective to the reproductive ecology and cryptic diversity of wild *Heliopora*. Previous work has documented reproductive-cycle variation in coral antioxidant enzyme activity (Murphy et al., 2019) and mtDNA responses to experimentally imposed stress in an octocoral (Shimpi et al., 2024). Here, we extend these lines of investigation to field comparisons across the brooding period and among genetic subclades. The resulting observations provide initial comparative data on mtDNA integrity in the ecological settings in which coral reproduction occurs. Two comparisons are particularly informative. Within coe.3, the change in estimated mtDNA damage between sampling periods differed between KR and YIS, which were sampled on the same dates. This inference comes from a direct comparison of changes between sites, rather than from contrasting a significant result at one site with a non-significant result at another. Separately, sp.3 had higher estimated mtDNA damage than coe.3 among colonies collected at the same site on the same date. Together, these comparisons identify temporal and subclade-associated patterns that could be overlooked in surveys restricted to one site or in analyses that pool cryptic lineages. Their biological causes remain unresolved because reproductive stage, sex, microhabitat and assay performance were not fully controlled.

### *SOD*: relief of antioxidant demand after gamete release?

The lower *SOD* expression during brooding fits evidence that antioxidant defences track the reproductive cycle in corals. In *Pocillopora damicornis*, activities of SOD, catalase and other antioxidant enzymes varied with the lunar cycle of planula release (Murphy et al., 2019). The two studies measured different parameters (transcripts versus enzyme activity) in different species, so the direction of change need not match.

We propose two non-exclusive explanations. The first is a demand hypothesis. In the weeks before brooding, *Heliopora coerulea* females provision eggs larger than 800 µm (Babcock, 1990) and males complete spermatogenesis. Increased respiratory demand could elevate mitochondrial superoxide production (Lesser, 2006). Superoxide dismutase is the first line of defence against this, so its expression should be highest in late gametogenesis and fall once gametes are released. The lower values in the sampled female and males are compatible with this hypothesis, but do not establish sex-specific changes. In females, movement of developing offspring to the surface brood should not be equated with sperm release by males. The second is a tissue-composition hypothesis. Before brooding, gonads full of maturing gametes may contribute a large share of the RNA in a fragment. If gonadal tissue expresses *SOD* strongly, its loss at brooding would lower *SOD* per unit RNA even if no cell changed its expression. These hypotheses make different predictions: the first predicts lower *SOD* in somatic tissue as well, and the second predicts no change once gonad content is accounted for. Histology of the gonad samples collected on 13 July, or dissected tissue, could separate them.

No differences in *HSP70*, *HSP90* or *GPX* expression were detected, and the confidence intervals constrain the magnitude of possible changes in these samples. However, the absence of a detectable change does not establish physiological stability. Because the *SOD* result also did not survive multiple-testing correction, the data do not demonstrate a response specific to superoxide detoxification. Whether reproductive stage affects the use of these genes as heat-stress markers requires larger samples, even in heat-tolerant *H. coerulea* (Kayanne et al., 2002; Guzman et al., 2019).

### *D2R* and *CRY1*: candidates for reproductive timing

The *D2R* result is not significant but provides a hypothesis for follow-up. Dopamine inhibited spawning in *Acropora tenuis*, with pharmacological evidence favouring D1-like rather than D2-mediated signalling (Isomura et al., 2013). In *Heliopora*, historical HC-A and HC-B differ in reproductive timing (Taninaka et al., 2018) and carry fixed SNPs in *D2R*-like and *CRY1* sequences (Iguchi et al., 2019). These findings do not establish a role for *D2R* in *Heliopora* gamete release. One possibility is that signalling through this receptor changes around gamete release, but the decrease here was strongest in one male colony and was not evident in the female. Tissue composition and sex-specific regulation are alternative explanations that cannot be separated with this sample. No difference in *CRY1* expression was detected. Sampling at a fixed time of day would help distinguish reproductive effects from possible daily variation in clock-gene expression.

### *mtMutS*: mitochondrial genome maintenance around brooding

*mtMutS* was nominally higher by a similar amount in all three brooding-period colonies, although the difference was not significant (*p* = 0.24). The 1.46-fold estimate is close to the 1.37–1.44-fold increases seen under heat and low pH in *Sclerophytum* (Shimpi et al., 2024). One hypothesis is that colonies increase mitochondrial genome maintenance when the cost of mtDNA errors is highest. Possible contributors include reproductive metabolic demand in both sexes and mitochondrial provisioning during oogenesis in females. However, neither process was measured here, and the *mtMutS* difference was not statistically supported. A general mitochondrial response to reproductive demand is therefore a hypothesis worth testing. The contrast with *COI*, for which no difference was detected, is also of interest. Octocoral mitochondrial transcripts are processed without tRNA punctuation (Shimpi et al., 2017), so different steady-state levels of *mtMutS* and *COI* could reflect gene-specific regulation or RNA turnover. This is speculative, and testing it needs the transcription units of the *H. coerulea* mitogenome to be mapped.

### mtDNA integrity: possible associations with site and reproductive timing

At KR, neither mtDNA integrity nor copy number showed a detectable difference across sampling periods, including in a repeat assay of the same DNA samples. This technical repeat does not increase biological replication. The clearest mitochondrial signal came from YIS, where damage rose during brooding, and the change differed from that at KR on the same date. Damage in coe.3 colonies sampled outside the brooding period was similar in 2014 and 2017, despite differences in sampling month and storage time, so the increase at YIS during brooding stands out against a consistent background. High water flow at YIS might be expected to buffer reproductive costs, because faster flow improves gas exchange and coral survival under heat stress (Nakamura and van Woesik, 2001). The damage data do not support that expectation.

We suggest that local conditions add to the reproductive load. The YIS colonies sampled before brooding included the shallowest and warmest of the study (0.6 m, up to 32 °C at collection), so YIS colonies may experience higher irradiance and temperature peaks between tides despite strong flow. If the oxidative load of reproduction adds to that of the environment, mtDNA damage would appear first where the environmental load is already high. Two alternatives cannot be excluded: YIS colonies may have been at a later reproductive stage on 21 July, and the noisy long-fragment assay may exaggerate a smaller effect. We have no continuous flow, temperature or light records, so site effects cannot yet be attributed to any one factor.

The size of the YIS increase (10.7 lesions per 10 kb) is larger than lesion frequencies after laboratory heat (1.3) or low pH (3.2) in *Sclerophytum* (Shimpi et al., 2024). These are relative estimates from different taxa and assays and use different lesion estimators (Poisson here versus the Rothfuss approach in Shimpi et al., 2024), so their magnitudes are not directly comparable. Long-fragment duplicates were noisy, and changes in tissue composition can affect amplification. For example, eggs or embryos in sampled tissue, or PCR inhibitors, could contribute alongside real lesions. The YKS colonies sampled during brooding, all female, showed a similar but non-significant increase. Brooding extends the maternal investment for 6–14 days (Babcock, 1990), so a sex-specific test of mtDNA damage during brooding is a priority.

Subclade sp.3 carried more estimated mtDNA damage than coe.3 at the same site and date. Differences in reproductive stage are one possible explanation. Historically defined HC-A matured earlier than HC-B around Sekisei Lagoon (Taninaka et al., 2018), but HC-A then included the groups subsequently resolved as sp.2 and sp.3 (Taninaka et al., 2021). Thus, those observations cannot establish the reproductive stage of the sp.3 colonies sampled on 13 June 2017. Our 2014 field records list colonies of both historical HC-A and HC-A′ as past spawning on 13 July, when HC-B had not yet spawned. If sp.2 also reproduces earlier than coe.3, the lack of a difference between sp.2 and coe.3 suggests that reproductive timing alone does not explain the higher damage in sp.3. The 2014 sp.3 colonies sampled at YKS after gamete release also had high estimated damage, but subclade and reproductive state are confounded in that comparison. Intrinsic differences among subclades remain another possibility. Sampling genetically assigned colonies at matched reproductive stages is needed to distinguish these explanations.

### mtDNA copy number and the nuclear reference

The replicate run supported the absence of a detectable copy-number difference at KR, with similar estimates from *ACTB* and *SRP54*. This supports *SRP54* performance in that run, but does not validate it across all subclades. The problem lay with the main *SRP54* plate, whose Cq values depended on the threshold setting and stretched real differences among colonies. *SRP54* signal was also lowest in colonies with the highest estimated mtDNA damage, which suggests that a sample-level factor affected both assays, such as DNA quality or damage to nuclear as well as mitochondrial DNA; the data cannot distinguish these possibilities. Copy-number comparisons at YIS, YKS and among subclades rest on that plate and remain unresolved. *SRP54* also failed in all three KAT colonies (sp.2) and in one Amami colony. The primers sit in intron sequence, which is more polymorphic than coding sequence, so primer-site variation among colonies or subclades is a likely cause of these failures (not tested here).

Changes in mtDNA content cannot explain the plate-level instability. The *H. coerulea* nuclear genome is about 430 Mb and the mitogenome 18,957 bp (Ip et al., 2023). Even 1,000 mtDNA copies per diploid cell would make up only about 2% of total DNA. Future copy-number work in *Heliopora* needs two or more nuclear references validated across lineages and run on the same plate as the mitochondrial assay, as in the replicate run here and with *ACTB* in *Sclerophytum* (Shimpi et al., 2024). In Sclerophytum, higher mtDNA copy number was associated with lower mtDNA damage under stress (Shimpi et al., 2024). Here, mtDNA quantity per DNA input varied little among colonies and was not associated with estimated damage, so this relationship could not be tested. mtDNA copy number is beginning to be used as a field stress indicator in cnidarians (Çalıcı et al., 2026); measuring it together with mtDNA damage, as here, would allow the relationship to be tested directly.

### Implications and future directions

This study provides an exploratory field-based framework for investigating mtDNA integrity in wild corals and offers preliminary effect sizes to guide future research. Although interpretation is constrained by small sample sizes, unconfirmed reproductive stages, the absence of repeated measurements of individual colonies and some assay uncertainties, the findings highlight important directions for further investigation. Future studies should follow individually tagged colonies across confirmed reproductive stages, account for sex and local environmental conditions, and compare genetically distinct subclades at matched reproductive stages. Improved assay validation, including the use of single-copy nuclear reference genes validated across subclades and DNA damage standards, will also be essential for obtaining more robust estimates of mtDNA copy number and damage.

Understanding mitochondrial integrity may be particularly relevant in octocorals, whose mitochondrial genomes encode mtMutS, a putative DNA mismatch-repair protein that is unusual among animal mitochondrial genomes. As mitochondria support the energetic demands of gametogenesis and brooding, and mtDNA is maternally inherited through the egg, investigating its integrity across reproductive cycles may provide insights into the relationship between mitochondrial biology, reproductive success and colony health. In this context, studying wild octocorals such as the heat-tolerant *H. coerulea* (Kayanne et al., 2002) could offer a valuable perspective on the contribution of mitochondrial processes to coral resilience.

## Conclusions

To our knowledge, this study provides the first field measurements of mtDNA damage in wild corals across a natural reproductive period. In *H. coerulea* subclade coe.3, estimated mtDNA damage increased during brooding at Yonara Iriomote Slope (+10.7 lesions per 10 kb), but not at Kohama Reef, with the temporal change differing between sites (exploratory *p* = 0.023). In the 2017 comparison, sp.3 had greater estimated mtDNA damage than coe.3 (+5.5 lesions per 10 kb). These exploratory findings highlight the importance of considering site and cryptic subclade when investigating mtDNA integrity in the context of coral reproduction. As *Heliopora* broods in midsummer, when water temperatures at our study sites were 28–32 °C, understanding mitochondrial responses during reproduction may become increasingly relevant as oceans warm. If links with reproductive performance, larval quality and recruitment can be established, mtDNA measures could ultimately help identify colonies, sites and lineages potentially vulnerable to reproductive impairment.

## Data availability statement

Raw qPCR instrument files (.eds) and exports, LinRegPCR files, sample metadata and Python scripts that reproduce all results, tables and figures are provided as Supplementary Data S1 and are archived at Zenodo (https://doi.org/10.5281/zenodo.24457821). The code is also available at https://github.com/marinerealm/Heliopora-mtDNA-reproduction.

## Acknowledgements

Claude (Anthropic) was used to assist with drafting the text, and ChatGPT-6.1 MAX (OpenAI) to assist with editing and formatting the manuscript. The authors checked all text and take full responsibility for the content of this article.

## Author contributions

Nina Yasuda (N.Y.) and Gaurav G. Shimpi (G.G.S.) conceived the study. N.Y. collected the samples. G.G.S. performed the laboratory analyses, checked the analysis code and results, and drafted the manuscript. Both authors reviewed the manuscript.

## Financial support

This work was supported by the Japan Society for the Promotion of Science (JSPS) KAKENHI (N.Y., grant numbers JP26H02558, JP25K21817, JP25H01203, JP24K02104 and JP24H00079); and the Japan Science and Technology Agency (JST) CREST, Japan (N.Y., grant number JPMJCR23J2).

## Conflict of interest

The authors declare none.

## Ethical standards

*Heliopora* samples collected in 2014 and 2017 were obtained under special collection permits issued to Nina Yasuda by the Okinawa Prefectural Government (permit Nos. 26-10 and 28-78, respectively). Coral collection within the marine park areas of Iriomote-Ishigaki National Park was also authorized by the Ministry of the Environment, Japan (permit Nos. 1405302 and 140718). Sampling was conducted in accordance with the conditions of the relevant permits and applicable Japanese regulations.

## Supplementary material

Supplementary Table S1. Primer sequences and amplification efficiencies.

Supplementary Table S2. Exploratory mtDNA data from sp.3 colonies collected at YKS after gamete release (17 July 2014) and archived DNA (2007–2011; sp.2 and sp.3).

Supplementary Figure S1. Association of estimated mtDNA damage with SRP54 quantity (A) and short-COI quantity (B) per DNA input among colonies, within sampling groups. Plotting code was prepared with assistance from Claude (Anthropic); the authors checked the figure.

Supplementary Data S1. Raw qPCR instrument and LinRegPCR files, sample metadata and reproducible analysis code.

## Notes

https://doi.org/10.5281/zenodo.24457821

### Competing Interest Statement

The authors have declared no competing interest.

