## Supplementary Table S1, S2 and Supplementary Figure S1 for "Mitochondrial DNA integrity and gene expression across the brooding period and among subclades of the *Heliopora* species complex"


#### Contents


Supplementary Table S1. Primer sequences and amplification efficiencies.

Supplementary Table S2. Exploratory mtDNA data from sp.3 colonies collected at YKS after gamete release (17 July 2014) and archived DNA (2007–2011; sp.2 and sp.3).

Supplementary Figure S1. Association of estimated mtDNA damage with SRP54 quantity and short-COI quantity per DNA input among colonies, within sampling groups.


Supplementary Data S1 (raw qPCR instrument files and exports, LinRegPCR files, sample metadata and the Python scripts that reproduce all results, tables and figures) is provided as a separate file and is archived at Zenodo (https://doi.org/10.5281/zenodo.24457821).

#### Supplementary Table S1. Primer sequences and amplification efficiencies.

Primer sequences are given 5′–3′. Efficiency is the amplification factor per cycle (2.0 = 100%), measured on the plates of this study: LinRegPCR amplicon means for the cDNA plates and the long-COI plate, and LinRegPCR-style estimates from raw amplification curves for the SRP54 and short-COI DNA plates. The ACTB DNA value is from the replicate run (14 March 2018).

| Gene / assay | Product | Used on | Forward primer | Reverse primer | Amplicon (bp) | Efficiency |
|---|---|---|---|---|---|---|
| ACTB | Beta-actin | cDNA (reference); DNA (replicate run, nuclear reference) | actB-F: TCTGGTATGTGCAAAGCTGG | actB-R: CCATATCATCCCAGTTCGTGAC | 107 | 1.915 (cDNA); 1.856 (DNA) |
| RPL12 | Ribosomal protein L12 | cDNA (reference) | rpl12-F: ATGCCTCCTAAGTTCGATCC | rpl12-R: GAACAGTCACTTTGAGTCCC | 142 | 1.963 |
| SRP54 | Signal recognition particle 54 | cDNA (rejected reference); DNA (nuclear reference) | srp54-F: GTTACACAGAAATGGATCCTGT | srp54-R: CTCGCCTGAGATTCACAAGC | 184 | 1.764 (cDNA); 1.804 (DNA) |
| D2R[a] | Dopamine receptor 2-like | cDNA | d2rF: TCTTTCGGTGAATGACTCTG | d2rR: AACGCCAGTAAGACAAGAC | 150 | 1.952 |
| CRY1 | Cryptochrome 1 | cDNA | cry1BF: GGTTCTATCTGCTGAAGGAG | cry1BR: CCAAGGTATGATACAGCAGG | 150 | 1.910 |
| mtMutS | Mitochondrial MutS homologue | cDNA | mtMutSF: TGACAGAGACAAAGTAGCTCG | mtMutSR: CTAGCATTAGGTTCAGAGGG | 149 | 1.947 |
| COI[b] | Cytochrome c oxidase I | cDNA | COI_smlF: TAATTCTGCCGGGATTTGG | COI_octoR: ATCATAGCATAGACCATACC | 96 | 1.953 |
| SOD | Superoxide dismutase | cDNA | sodF1: GATGCAGAAAGGCACGTTGG | sodR: TGCACCACAATTGAACGACCA | 134 | 1.924 |
| CAT | Catalase | cDNA | catF: GGTGAATCTGGTAGTGCTGA | catR: GTGATGAAGTCCCAAAACATGT | 209 | 1.836 |
| GPX | Glutathione peroxidase | cDNA | gpxF: TTTGGTAATCAGGAACCAGAT | gpxR: CTTBGCAAAATTCCACTTTAT | 183 | 1.919 |
| HSP70 | Heat-shock protein 70 | cDNA | hsp70F: ATCATCGCGAATGACCAAGG | hsp70R: GCATCTGTGACCTTCTTGCC | 344 | 1.926 |
| HSP90 | Heat-shock protein 90 | cDNA | hsp90F: GGAAATTTTCCTCAGGGAACTC | hsp90R: AACCCAACACCAAATTGACC | 291 | 1.933 |
| COI-small[b] | mtDNA, 96 bp | DNA (copy number; damage reference) | COI_smlF: TAATTCTGCCGGGATTTGG | COI_octoR: ATCATAGCATAGACCATACC | 96 | 1.825 |
| COI-large | mtDNA, 1,124 bp (COII–igr–COI region) | DNA (damage) | COI_octoF: CCATAACAGGACTAGCAGCATC | COI_octoR: ATCATAGCATAGACCATACC | 1,124 | 1.764 |

[a] D2R-like: partial class A G-protein-coupled receptor (TSA IABP01020958). Its closest matches are coral genes annotated as dopamine or octopamine receptor-like (automated predictions). No D2-type dopamine receptor has been described in corals; the only coral dopamine receptor sequences reported are D1-like (Isomura et al. 2013).

[b] The same primer pair was used for COI expression (cDNA) and for the short-COI (COI-small) DNA assay.

IUPAC code in GPX reverse primer: B = C, G or T. igr, intergenic region. Values are produced by scripts/06_supplementary_tables.py in Supplementary Data S1.

### Supplementary Table S2. Exploratory mtDNA data from sp.3 colonies collected at YKS after gamete release (17 July 2014) and archived DNA (2007–2011; sp.2 and sp.3).

These colonies were not used in the main tests. Copy number (SRP54-normalised, fold) and lesions per 10 kb (Poisson) are expressed relative to the 2014 coe.3 colonies sampled before brooding (13 July 2014; all three sites pooled). Subclades follow Taninaka et al. (2021).

| Colony | Site | Subclade (historical label) | Collection date | DNA stock (ng $\mu l^{-1}$) | Copy number (fold) | Lesions per 10 kb | Note |
| --- | --- | --- | --- | --- | --- | --- | --- |
| **sp.3, Yonara Kohama Slope, after gamete release (17 July 2014)** | | | | | | | |
| SHC518 | Yonara Kohama Slope (YKS) | sp.3 (HC-A) | 17 Jul 2014 | 14.2 | 1.58 | 6.2 | |
| SHC519 | Yonara Kohama Slope (YKS) | sp.3 (HC-A) | 17 Jul 2014 | 42.2 | 6.49 | 27.9 | |
| SHC524 | Yonara Kohama Slope (YKS) | sp.3 (HC-A) | 17 Jul 2014 | 39 | 3.28 | 13.3 | Labelled SHC520 on the SRP54 and short-COI plates (SHC520 is in no sample list) |
| **Archived DNA (2007–2011)** | | | | | | | |
| AMM10 | Amami | sp.2 (HC-A′) | Unknown | 27 | 2.29 | 14.5 | |
| AMM4 | Amami | sp.2 (HC-A′) | Unknown | 8.38 | 3.24 | 7.1 | |
| AMM6 | Amami | sp.2 (HC-A′) | Unknown | 11.7 | – | 9.6 | SRP54 failed; excluded from copy number |
| KUM10 | Kumejima | sp.3 (HC-A) | Unknown | 75 | 3.81 | 12.1 | |
| KUM11 | Kumejima | sp.3 (HC-A) | Unknown | 22.5 | 3.29 | 22.5 | |
| KUM9 | Kumejima | sp.3 (HC-A) | Unknown | 7.6 | 2.99 | 40.0 | |
| KAT10 | Okinawa (KAT) | sp.2 (HC-A′) | 14 Mar 2011 | 58 | – | 11.2 | SRP54 failed (off-target melt peak); excluded from copy number |
| KAT12 | Okinawa (KAT) | sp.2 (HC-A′) | 14 Mar 2011 | 93.6 | – | 10.2 | SRP54 failed (off-target melt peak); excluded from copy number |
| KAT9 | Okinawa (KAT) | sp.2 (HC-A′) | 14 Mar 2011 | 11 | – | 21.8 | SRP54 failed; excluded from copy number |
| OUR2 | Okinawa (OUR) | sp.3 (HC-A) | 2007 | 80 | 2.72 | 13.6 | |
| OUR3 | Okinawa (OUR) | sp.3 (HC-A) | 2007 | 33.8 | 4.51 | 17.4 | |
| OUR6 | Okinawa (OUR) | sp.3 (HC-A) | 2007 | 11.6 | 4.62 | 32.8 | |
| ZIN10 | Okinawa (ZIN) | sp.3 (HC-A) | 14 Mar 2011 | 37 | 1.91 | 5.8 | |
| ZIN11 | Okinawa (ZIN) | sp.3 (HC-A) | 14 Mar 2011 | 33.8 | 1.12 | 10.4 | |
| ZIN12 | Okinawa (ZIN) | sp.3 (HC-A) | 14 Mar 2011 | 25.8 | 1.78 | 8.2 | |

–, not estimated because SRP54 amplification failed. Subclade, site, collection year and DNA storage are confounded in these groups, so no tests were run. High apparent lesion frequencies in archived DNA most likely reflect some degradation during storage. Values are produced by scripts/06_supplementary_tables.py in Supplementary Data S1.

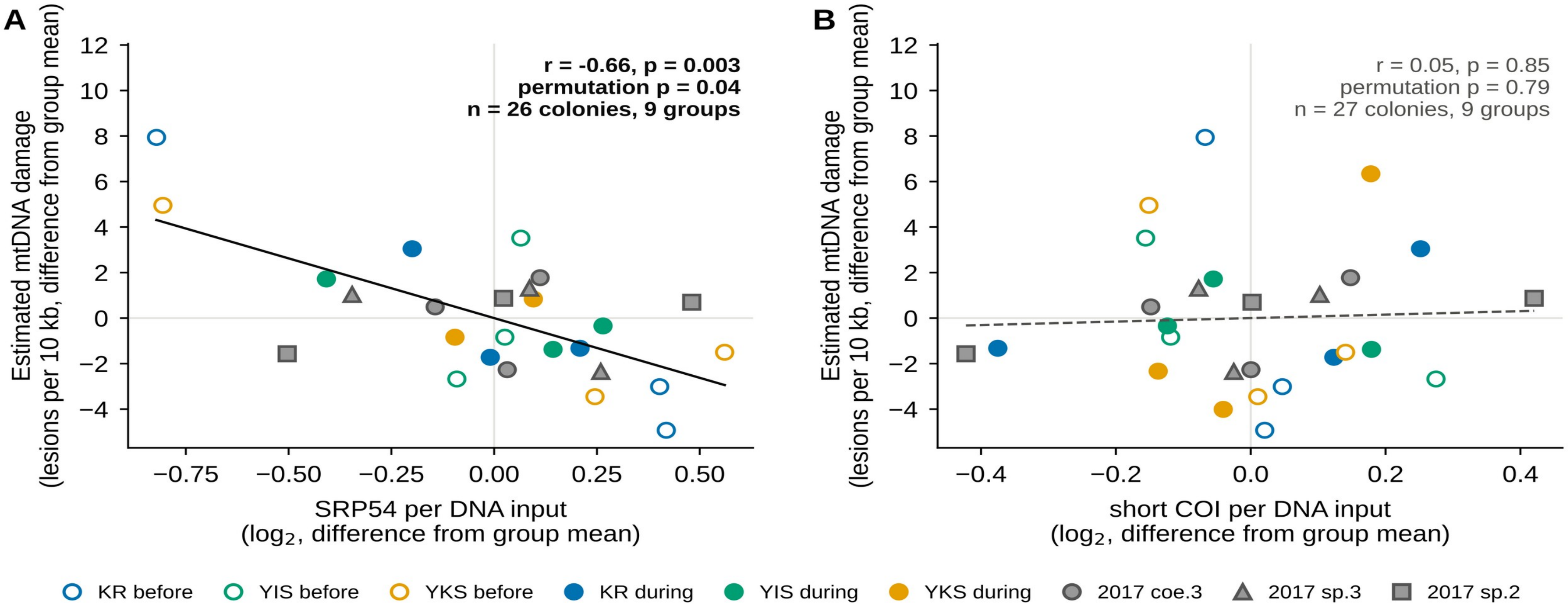


**Supplementary Figure S1.** Association of estimated mtDNA damage with SRP54 quantity (A) and short-COI quantity (B) per DNA input among colonies, within sampling groups. Each point is one colony; values are differences from the mean of the colony's sampling group (2014: site × period, with KR, YIS and YKS sampled before and during brooding; 2017: subclades coe.3, sp.3 and sp.2; nine groups of three colonies). Damage is in lesions per 10 kb. Pearson $r$ was tested with $df = n - 10$ (null hypothesis: no linear association); permutation $p$ is from shuffling values among colonies within groups (20,000 permutations). $n = 26$ for SRP54 (SHC701 excluded because SRP54 failed) and 27 for short COI. Lines are least-squares fits (solid, $p < 0.05$; dashed, $p \geq 0.05$). Open circles, before brooding; filled circles, during brooding; grey symbols, 2017 subclades. KR, Kohama Reef; YIS, Yonara Iriomote Slope; YKS, Yonara Kohama Slope. Plotting code was prepared with assistance from Claude (Anthropic); the authors checked the figure.
